# A single-cell transcriptomic atlas of head and neck squamous cell carcinoma with human papillomavirus quantification

**DOI:** 10.64898/2026.12.10.772974

**Authors:** K. M. Tahsin Hassan Rahit, Jinsu An, Maria Mansi, Jooyoung Hyun, Constance H. Li, Pinaki Bose

## Abstract

Single-cell RNA-sequencing data for Head and neck squamous cell carcinoma (HNSCC) are scattered across several independent studies, each processed with a different pipeline, reference and annotation scheme, which makes cross-study analysis difficult to reproduce. We processed 388 publicly available HNSCC whole-transcriptome FASTQs from 218 patients from 13 public studies through one uniform, version-controlled reproducible pipeline. We used a customized human papillomavirus (HPV) reference genome to process all samples. Because the cohort spans HPV-positive and -negative tumours and the pipeline aligned to a hybrid reference, the resource also carries a per-cell viral-load layer that human-only references lack. Together, we present here a HPV-quantified single-cell transcriptomic data resources that provides the HNSCC research community harmonized per-sample count matrices, reconciled author-reported metadata, and an integrated resulting atlas of 1,586,161 cells from 310 samples with batch-corrected embeddings and a tissue-matched cell-type annotation with detailed technical validation. To our knowledge, this is the largest uniformly processed HNSCC single-cell resource designed for reuse and extension.

## Background & Summary

Head and neck cancers account for roughly 946,000 new cases and 482,000 deaths worldwide each year, with more than 770,000 cases arising in the oral cavity, oropharynx, hypopharynx, and larynx ^1^. Approximately 90% of head and neck cancers are head and neck squamous cell carcinomas (HNSCC)^2^. These tumours arise across distinct anatomical subsites, including the oral cavity, oropharynx, hypopharynx, and larynx. They follow two major etiological paths - carcinogen-driven disease linked to tobacco and alcohol use, and viral disease driven primarily by high-risk human papillomavirus (HPV) ^3^. Despite advances in surgery, chemoradiotherapy, and immune checkpoint blockade, clinical outcomes remain uneven across subsites and patient groups ^4^. Treatment response and disease progression depend heavily on the tumour microenvironment, where malignant, immune, and stromal cells interact in complex ways ^4,5^. Bulk transcriptomics averages these compartments together and masks critical cell states. Single-cell RNA sequencing (scRNA-seq) overcomes this limit by resolving cellular diversity at single-cell resolution ^5^.

Over the past decade, public HNSCC scRNA-seq datasets have grown rapidly across repositories. However, these data remain fragmented across independent studies. Individual cohorts typically enroll small numbers of patients and reflect narrow anatomical or clinical subsets ^6^. More importantly, each study processes raw reads with different alignment references, quality-control cutoffs, and cell-type vocabularies ^7,8^. Merging pre-processed count matrices from separate studies therefore introduces technical confounding that is difficult to separate from true biology. Reproducing cross-study analyses often requires teams to rebuild integration workflows from scratch ^8^. Large-scale organ and cancer cell atlases have shown that harmonized, consensus-annotated resources are essential for reliable discovery and benchmarking ^6,9^.

HNSCC poses an additional technical challenge that general single-cell workflows overlook. Standard pipelines align sequencing reads only to the human reference genome. As a result, viral transcripts are discarded during alignment, leaving per-cell HPV expression absent from nearly all processed HNSCC datasets. Yet recent single-cell and bulk transcriptomic studies show that viral gene expression varies widely within HPV-positive tumours and shapes malignant cell states and clinical outcomes ^10,11^. Recovering HPV transcripts directly from scRNA-seq reads adds critical biological resolution beyond binary clinical labels ^12^. Per-cell viral quantification separates transcriptionally active malignant cells from uninfected epithelial, immune, and stromal cells within the same tumour ^13,14^. It also enables direct comparison of viral-high and viral-low cancer states alongside host gene programmes and immune remodelling ^10,15^. In addition, pairing measured viral transcription with author-reported HPV status helps flag discordant or transcriptionally quiet samples across cohorts^11,12^.

Recent integration efforts have started to address cohort fragmentation in HNSCC. One unified atlas combined four datasets spanning 78 patients (274,911 cells) to study HPV- and sex-associated tumour microenvironment variation ^16^. Another atlas integrated 54 patients (over 230,000 cells) to resolve HPV-negative disease ^17^. Both resources remain limited in scale and HPV coverage, and neither provides validated per-cell viral quantification from uniformly reprocessed raw reads.

Here, we present *HNSCope* (**H**ead and **N**eck **S**ingle-**C**ell **ope**n atlas), a large-scale, HPV-aware single-cell transcriptomic resource built from raw sequencing reads. Starting from 505 candidate public samples, we identified and uniformly reprocessed 388 valid 10x droplet gene-expression samples from 218 patients across 13 studies (Table 1) ^10,18–29^. Every sample was processed through a single reproducible pipeline and aligned to a hybrid reference combining human GRCh38 with eight high-risk HPV genomes. HNSCope provides 388 harmonized Cell Ranger count matrices sharing a common human-plus-HPV feature space. It offers reconciled sample metadata covering clinical and assay variables and includes a per-sample and per-cell HPV viral-load quantification layer. As a secondary record, we provide an integrated atlas of 1,586,161 cells from 310 quality-controlled samples (173 patients, 12 studies), complete with batch-corrected embeddings and tissue-matched consensus cell-type annotations.

**Table 1.** Overview of the processing cohort and the integrated atlas. Cells are Cell Ranger-called cells for the cohort and cells retained after quality control for the atlas.

| **Characteristic** | **Processing cohort** | **Final Atlas** |
|---|---|---|
| Studies | 13 | 12 |
| Patients | 218 | 173 |
| Samples (libraries) | 388 | 310 |
| Gene-expression / V(D)J-TCR libraries | 360 / 28 | 310 / 0 |
| Cells | 2,109,935 (Cell Ranger-called) | 1,586,161 (after QC) |
| **10x kit, n (%)** |  |  |
| 3′ v2 | 180 (46.4) | 169 (54.5) |
| 3′ v3 | 94 (24.2) | 75 (24.2) |
| 5′ (SC5P-R2 / SC5P-PE) | 114 (29.4) (91 / 23) | 66 (21.3) (46 / 20) |
| **Specimen, n (%)** |  |  |
| Tumour | 223 (57.5) | 194 (62.6) |
| Blood or PBMC | 50 (12.9) | 44 (14.2) |
| Lymph node | 46 (11.9) | 27 (8.7) |
| Adjacent non-tumour | 40 (10.3) | 40 (12.9) |
| Pre-cancerous | 14 (3.6) | 5 (1.6) |
| Benign polyp | 10 (2.6) | 0 |
| Healthy tonsil | 5 (1.3) | 0 |
| **Sequencer, n (%)** |  |  |
| NextSeq 500 | 124 (32.0) | 113 (36.5) |
| NovaSeq 6000 | 100 (25.8) | 81 (26.1) |
| HiSeq X Ten | 65 (16.8) | 56 (18.1) |
| HiSeq 4000 | 61 (15.7) | 60 (19.4) |
| HiSeq 3000 | 38 (9.8) | 0 |
| **Per sample, median (IQR)** |  |  |
| Cells | 3,984.5 (2,310.5–8,300.8) | 3,843.0 (2,081.0–7,943.8) |
| Mean reads per cell | 51,092.5 (34,748.0–93,441.3) | 53,227.5 (37,954.8–106,096.0) |
| Median genes per cell | 1,649.5 (1,340.8–2,107.5) | 1,666.0 (1,404.0–2,143.8) |
| Sequencing saturation (%) | 84.7 (66.4–92.3) | 83.1 (65.0–91.9) |

HNSCope advances existing HNSCC single-cell collections in four key ways. First, it improves scale and consistency by processing 388 samples from 13 studies through one uniform workflow, reducing pipeline-driven batch effects in cross-study comparisons. Second, it ensures reproducibility and extensibility through version-pinned software, recorded parameters, and containerised execution, allowing new cohorts to be added over time. Third, it deepens cell-type annotation by combining marker scoring with a custom, tissue-matched HNSCC model that resolves malignant epithelial, immune, and stromal compartments alongside per-cell confidence tiers and copy-number validation^30^. Fourth, it treats viral detection as a validated quantitative layer, supported by contig integrity checks, synthetic positive controls, and detection thresholds calibrated against author-reported HPV status. Together, these records support tumour microenvironment discovery, viral-stratified analyses, and large-scale benchmarking of single-cell integration and annotation methods.

## Methods

All processing of HNSCope was orchestrated by *ScForge*, a *Nextflow* (DSL2) ^31^ pipeline executed with *Apptainer* containers ^32^. Pipeline source, configuration and container definitions are available as described under Code availability. The upstream tier (acquisition → Cell Ranger → HPV quantification) produced the 388 matrices and the viral layer; the downstream tier produced the integrated atlas (Fig. 1a).

**Figure 1.**
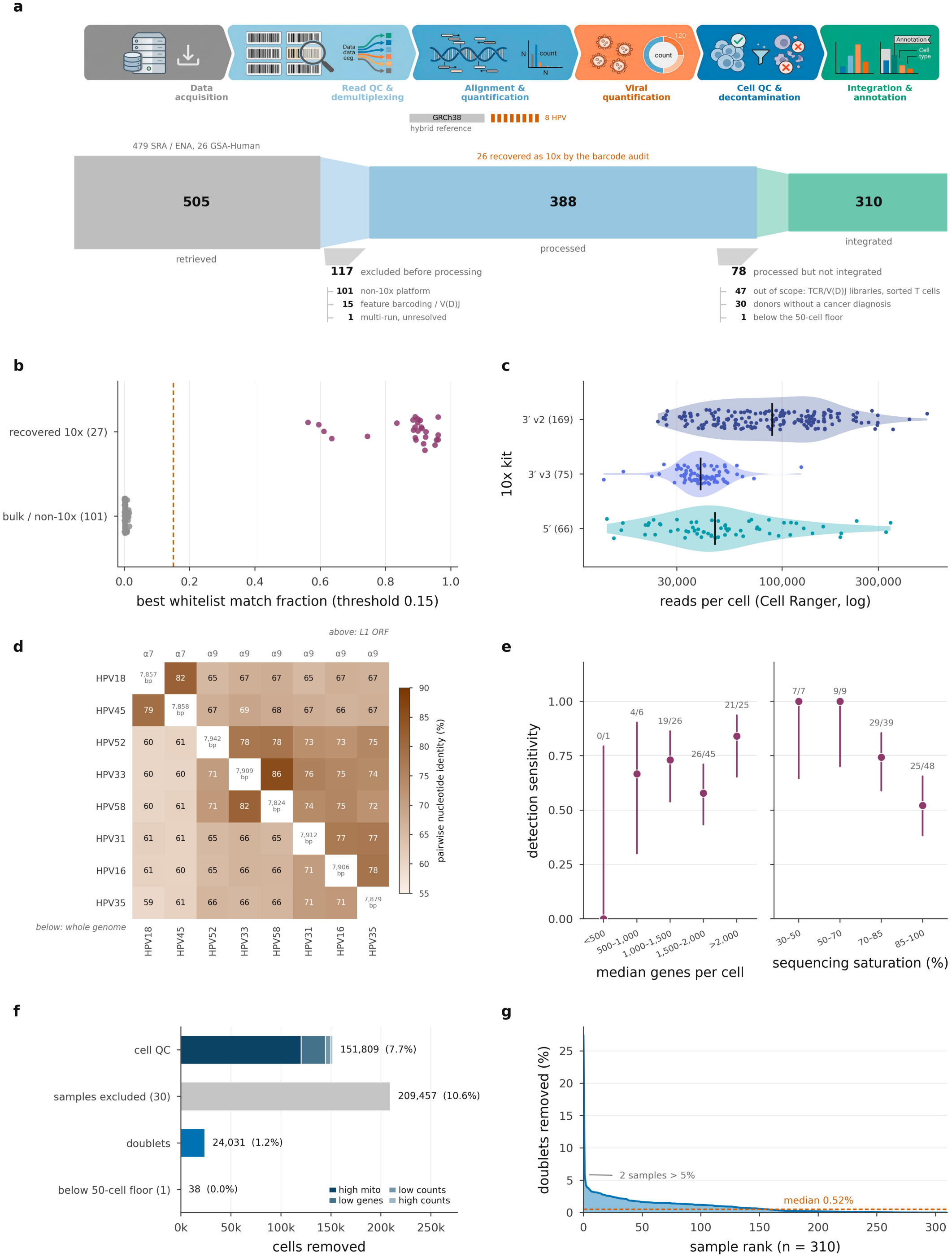
Pipeline and measurement design. 505 samples were retrieved, 388 processed and 310 integrated. (**a**) The six pipeline stages and the sample funnel; reads were aligned to a hybrid reference of GRCh38 and eight HPV genomes. (**b**) Barcode validation of the 128 libraries failing the initial 10x check: best fraction of reads matching a 10x barcode whitelist (v2, v3, v4 or 5’ v3). 101 bulk or non-10x libraries score at or below 0.016 and 27 10x libraries between 0.56 and 0.96; the 0.15 threshold (dashed) lies in the empty gap. (**c**) Reads per cell for the 310 atlas samples by 10x kit (3′ v2, 169 samples; 3′ v3, 75; 5′, 66; log scale, one dot per sample); 40-fold range (12,979 to 524,680); 3′ v2 median 2.3 times 3′ v3 (89,195 versus 39,341). (**d**) Pairwise nucleotide identity of the eight HPV genomes in the hybrid reference (global alignment): whole genome below the diagonal, L1 open reading frame above. Two blocks, alpha-7 (HPV18, 45; 79% genome, 82% L1) and alpha-9 (HPV16, 31, 33, 35, 52, 58; 65 to 82%, 72 to 86%), 59 to 61% and 65 to 69% between blocks. Every pair is below 90% L1 identity, the HPV-type-defining threshold ^39^. (**e**) Sensitivity of sample-level HPV detection (any viral UMI, overlap-aware counts) in the 103 author-reported HPV-positive atlas samples (70 detected, 68.0%), by median genes per cell and by sequencing saturation; Wilson 95% intervals. (**f**) Cells removed at each step of the downstream run, from 1,971,496 to 1,586,161 (19.5% removed). Quality control removed 151,809 cells (per sample, first failing criterion): mitochondrial reads >20% or >median + 5 MAD (120,265); genes <200 or <median −5 MAD (24,184); counts <500 or <median −5 MAD (5,405); counts >median + 5 MAD (1,955). MAD, median absolute deviation (log1p scale for genes and counts). Samples from 30 patients without a cancer diagnosis (209,457 cells; grayed). Doublets (24,031; *Scrublet* auto threshold ^43^; calls discarded if >30% of a sample). One sample with <50 cells dropped at merge (38 cells). (**g**) Doublet rate per sample (*Scrublet*), 310 atlas samples; median 0.52%, two samples above 5%.

### Source data and cohort assembly

Candidate studies were identified as public HNSCC scRNA-seq datasets and resolved to sequencing runs with *pysradb*. Raw reads were retrieved per experiment from the European Nucleotide Archive with an NCBI Sequence Read Archive fallback. ^33,34^ Samples from the GSA-Human archive ^35^ (study HRA003921; 13 experiments) were loaded through a two-step loader that preserves lane structure. The GSA-Human study loaded as 145 sequencing runs resolving to 26 experiments, of which 13 were gene-expression samples and 13 were matched immune-receptor companion libraries excluded from processing. Data acquisition and loading were kept separate from the main pipeline so that network-bound failures or checksum mismatches remained isolated from compute-bound pipeline failures. A single-cell-inclusive library-strategy filter retained droplet and related scRNA-seq runs while excluding bulk, ATAC, ChIP and other assays. The pipeline also performed a downstream 10x-compatibility check to ensure all were valid 10x reads.

The 505 experiments were initially compiled from the selected studies, irrespective of their scRNA-seq methods or chemistries. We processed every experiment through the same *ScForge* pre-processing stages, run with Nextflow. Runs obtained as SRA archives were extracted to FASTQ with fasterq-dump (SRA Toolkit; --split-files, --include-technical) ^36^ and the GSA-Human FASTQs were downloaded, verified and renamed by a separate staging script. FASTQ format was then checked, the barcode, cDNA and index reads were assigned and renamed to the Cell Ranger file convention, and the prepared read files were validated and screened again before alignment. Libraries that the read-length and entropy heuristic would reject were re-tested by the barcode-whitelist rescue, and each accepted sample was counted with cellranger count (*Cell Ranger 9.0.1*) against the hybrid GRCh38+HPV reference ^37^ (Fig. 1a). The hybrid reference was built with a dedicated Nextflow workflow. The human base was the 10x Genomics GRCh38-2024-A reference (GENCODE v44) ^38^. The eight HPV reference genomes were taken from PaVE: HPV16 (NC_001526.4), HPV18 (X05015.1), HPV31 (J04353.1), HPV33 (M12732.1), HPV35 (X74477.1), HPV45 (X74479.1), HPV52 (X74481.1) and HPV58 (D90400.1). For each of the eight HPV types, sequence and annotation were taken from the same Papillomavirus Episteme (PaVE) GFF record ^39^, which embeds its own FASTA, so gene coordinates match the sequence by construction. Each genome was added as a contig named chrHPV followed by the type (7,824 to 7,942 bp), giving 202 sequences in total. HPV gene records carried type-prefixed identifiers (for example HPV16_E6) and a protein_coding biotype. Overlapping isoforms were kept as separate gene models (for example E6* within E6, and E2 within E8^E2), which is why viral counts are also quantified with the overlap-aware counter described below. The index was built with *cellranger mkref 9.0.1*.

After the scRNA-seq raw files from quality-controlled samples were processed with the Cell Ranger pipeline, 388 samples were obtained (the cohort; Fig. 1a). 102 non-10x assays and 15 feature-barcode/V(D)J companion libraries were not considered for downstream processing. To filter out non-10x samples, each experiment’s raw reads were matched against the 10x cell-barcode whitelists, which separated genuine bulk libraries (whitelist match ≤0.016) from droplet single-cell data (0.56– 0.96) across an empty interval (Fig. 1b). The 388 cohort samples (218 distinct patients) originated from 13 accessions, 375 were from NCBI SRA/ENA and 13 were from GSA-Human (Tables 2 and 3). Three aggregated studies (GSE195832, GSE227156 and GSE206038) were entirely bulk and contributed no samples successfully processed by Cell Ranger and were thus excluded. The atlas includes patients that contribute paired tumour, adjacent-normal, blood or multi-region samples.

**Table 2.** Cohort composition and HPV summary, by study (GEO series). All 13 contributing studies with their HPV sample and cell counts. Specimen: T, tumour; N, adjacent non-tumour; B, blood or PBMC; LN, lymph node; P, pre-cancerous; BP, benign polyp; HT, healthy tonsil. Cells (Cell Ranger) are Cell Ranger-called cells; atlas cells are cells retained after quality control.

| Study/accession | Samples (patients) | 10x kit | Specimen | Author-reported HPV+ | Measured HPV+ | Median cells | Cells (Cell Ranger) | Atlas samples | Atlas cells |
|---|---|---|---|---|---|---|---|---|---|
| GSE139324<sup>19</sup> | 63 (37) | 3′v2 63 | B 32, T 26, HT 5 | 16 | 3 | 2,252 | 170,606 | 52 | 131,124 |
| GSE164690<sup>18</sup> | 51 (18) | 3′v2 51 | T 33, B 18 | 18 | 10 | 2,410 | 161,523 | 51 | 150,697 |
| GSE290927<sup>20</sup> | 40 (40) | 3′v3 40 | T 10, N 10, P 10, BP 10 | 0 | 1 | 9,675 | 386,627 | 21 | 181,482 |
| GSE180268<sup>21</sup> | 38 (6) | 5′ 38 | T 20, LN 18 | 38 | 4 | 1,672 | 102,715 | 0 | 0 |
| GSE181919<sup>22</sup> | 37 (23) | 3′v2 37 | T 20, N 9, LN 4, P 4 | 13 | 10 | 3,314 | 123,101 | 37 | 112,631 |
| GSE198315<sup>23</sup> | 36 (10) | 3′v3 36 | T 19, LN 10, N 7 | 0 | 0 | 11,077 | 417,179 | 36 | 368,012 |
| GSE226620<sup>24</sup> | 29 (29) | 5′ 19, 3′v2 10 | T 29 | 22 | 14 | 4,971 | 179,158 | 20 | 135,000 |
| GSE188737<sup>25</sup> | 24 (7) | 5′ 24 | T 12, LN 12 | 0 | 0 | 2,715 | 67,049 | 23 | 47,789 |
| GSE182227<sup>10</sup> | 23 (16) | 3′v2 19, 3′v3 2, 5′ 2 | T 20, N 3 | 18 | 19 | 7,257 | 160,420 | 23 | 148,032 |
| GSE173468<sup>26</sup> | 18 (14) | 5′ 18 | T 15, N 3 | 18 | 17 | 4,353 | 87,298 | 18 | 79,938 |
| HRA003921<sup>27</sup> (GSA-Human) | 13 (9) | 5′ 13 | T 8, N 5 | 6 | 6 | 8,077 | 85,381 | 13 | 80,146 |
| GSE206332<sup>28</sup> | 10 (3) | 3′v3 10 | T 5, N 3, LN 2 | 0 | 0 | 9,433 | 100,968 | 10 | 90,028 |
| GSE172577<sup>29</sup> | 6 (6) | 3′v3 6 | T 6 | 0 | 0 | 11,514 | 67,910 | 6 | 61,282 |
| Total | 388 (218) | 3′v2 180, 3′v3 94, 5′ 114 | T 223, B 50, LN 46, N 40, P 14, BP 10, HT 5 | 149 | 84 |  | 2,109,935 | 310 | 1,586,161 |

**Table 3.** Donor and sample characteristics, as reported by the source studies. Values are n (%) unless stated; percentages use all patients or samples in the column. A donor’s value is the value reported across its samples (no donor had conflicting values). T, N and stage are as reported, with AJCC 7th and 8th editions mixed; T4a and T4b were pooled as T4, N2a to N2c as N2, N3b as N3, and IVA and IVB as IV.

| Characteristic | Cohort patients (n = 218) | Cohort samples (n = 388) | Atlas patients (n = 173) | Atlas samples (n = 310) |
|---|---|---|---|---|
| **Sex** |  |  |  |  |
| Male | 172 (78.9) | 264 (68.0) | 138 (79.8) | 230 (74.2) |
| Female | 33 (15.1) | 62 (16.0) | 28 (16.2) | 57 (18.4) |
| Not reported | 13 (6.0) | 62 (16.0) | 7 (4.0) | 23 (7.4) |
| **Age, years** |  |  |  |  |
| Median (IQR) | 60.0 (52.0–68.5) | 60.0 (50.5–68.0) | 61.0 (53.8–69.3) | 60.0 (52.0–69.0) |
| Reported in years | 187 | 275 | 148 | 236 |
| Reported as age band only | 18 | 51 | 18 | 51 |
| Not reported | 13 | 62 | 7 | 23 |
| **Primary site** |  |  |  |  |
| Oral cavity | 64 (29.4) | 147 (37.9) | 64 (37.0) | 146 (47.1) |
| Oropharynx | 67 (30.7) | 105 (27.1) | 67 (38.7) | 105 (33.9) |
| Larynx | 46 (21.1) | 57 (14.7) | 27 (15.6) | 38 (12.3) |
| Oral cavity or oropharynx | 14 (6.4) | 18 (4.6) | 14 (8.1) | 18 (5.8) |
| Hypopharynx | 1 (0.5) | 3 (0.8) | 1 (0.6) | 3 (1.0) |
| Healthy donor | 11 (5.0) | 11 (2.8) | 0 | 0 |
| Not reported | 15 (6.9) | 47 (12.1) | 0 | 0 |
| **HPV status (author-reported)** |  |  |  |  |
| Positive | 78 (35.8) | 149 (38.4) | 64 (37.0) | 103 (33.2) |
| Negative | 86 (39.4) | 178 (45.9) | 85 (49.1) | 176 (56.8) |
| Not reported | 54 (24.8) | 61 (15.7) | 24 (13.9) | 31 (10.0) |
| **T category** |  |  |  |  |
| T1 | 25 (11.5) | 41 (10.6) | 25 (14.5) | 41 (13.2) |
| T2 | 51 (23.4) | 88 (22.7) | 51 (29.5) | 88 (28.4) |
| T3 | 40 (18.3) | 93 (24.0) | 40 (23.1) | 93 (30.0) |
| T4 | 28 (12.8) | 59 (15.2) | 28 (16.2) | 58 (18.7) |
| TX | 1 (0.5) | 2 (0.5) | 1 (0.6) | 2 (0.6) |
| Not reported | 73 (33.5) | 105 (27.1) | 28 (16.2) | 28 (9.0) |
| **N category** |  |  |  |  |
| N0 | 52 (23.9) | 82 (21.1) | 52 (30.1) | 82 (26.5) |
| N1 | 51 (23.4) | 86 (22.2) | 51 (29.5) | 85 (27.4) |
| N2 | 47 (21.6) | 103 (26.5) | 47 (27.2) | 103 (33.2) |
| N3 | 12 (5.5) | 28 (7.2) | 12 (6.9) | 28 (9.0) |
| NX | 1 (0.5) | 2 (0.5) | 1 (0.6) | 2 (0.6) |
| Not reported | 55 (25.2) | 87 (22.4) | 10 (5.8) | 10 (3.2) |
| **Stage group** |  |  |  |  |
| I | 3 (1.4) | 3 (0.8) | 3 (1.7) | 3 (1.0) |
| II | 16 (7.3) | 16 (4.1) | 12 (6.9) | 12 (3.9) |
| III | 18 (8.3) | 18 (4.6) | 14 (8.1) | 14 (4.5) |
| IV | 14 (6.4) | 14 (3.6) | 13 (7.5) | 13 (4.2) |
| Not reported | 167 (76.6) | 337 (86.9) | 131 (75.7) | 268 (86.5) |
| **Smoking** |  |  |  |  |
| Yes | 65 (29.8) | 111 (28.6) | 51 (29.5) | 97 (31.3) |
| Former | 17 (7.8) | 30 (7.7) | 13 (7.5) | 26 (8.4) |
| Never | 38 (17.4) | 71 (18.3) | 27 (15.6) | 60 (19.4) |
| Not reported | 98 (45.0) | 176 (45.4) | 82 (47.4) | 127 (41.0) |
| **Alcohol** |  |  |  |  |
| Yes | 60 (27.5) | 110 (28.4) | 53 (30.6) | 103 (33.2) |
| Occasional | 8 (3.7) | 12 (3.1) | 4 (2.3) | 8 (2.6) |
| No | 48 (22.0) | 82 (21.1) | 31 (17.9) | 65 (21.0) |
| Not reported | 102 (46.8) | 184 (47.4) | 85 (49.1) | 134 (43.2) |
| **Treatment status** |  |  |  |  |
| Treatment-naive | 117 (53.7) | 247 (63.7) | 111 (64.2) | 208 (67.1) |
| Immunotherapy-naive | 36 (16.5) | 62 (16.0) | 36 (20.8) | 62 (20.0) |
| Treated | 2 (0.9) | 2 (0.5) | 2 (1.2) | 2 (0.6) |
| Not reported | 63 (28.9) | 77 (19.8) | 24 (13.9) | 38 (12.3) |

### Read preparation and alignment

Prepared FASTQs were validated for format, read pairing and 10x compatibility. A barcode read length of 24–35 bp (16 bp cell barcode + 8–19 bp UMI) is expected, but this was a guide rather than a hard filter, because R1 reads in this dataset were sequenced to full length and were not rejected for falling outside the window. 10x-versus-bulk discrimination was made instead by an entropy heuristic backed by a barcode-whitelist rescue. The entropy heuristic alone can falsely reject genuine 10x libraries, for example when reads carry leading ambiguous bases that reduce the apparent whitelist match, so the rescue admitted a library when its exact-match fraction to the 10x known-good whitelist exceeded 0.15. This threshold was supported by the cleanly bimodal distribution of the two populations (Fig. 1b). Across a 128-library audit, true-10x libraries matched at 0.562–0.961 and bulk libraries at 0.000–0.016, so a single threshold between the two ranges recovered all 27 true-10x libraries with zero false rescues among the 101 bulk libraries. Exact, rather than 1-mismatch, matching was required, because a single permitted mismatch erased the separation. Per-sample chemistry was auto-detected by Cell Ranger for 353 samples and the other 35 samples (5′, SC5P-R2 etc.) was resolved with a second pass with a curated chemistry-library table(Fig. 1c).

### Processing integrity

All 388 cohort samples produced valid *Cell Ranger* outputs (metrics, HDF5, BAM). Reads were aligned and counted with *Cell Ranger 9.0.1* against a hybrid reference combining human GRCh38 with eight high-risk HPV genomes (types 16, 18, 31, 33, 35, 45, 52 and 58) from the Papillomavirus Episteme ^39^, each added as a separate contig with per-gene annotation (80 gene records, 104 exons, all on the sense strand) (Fig. 1d). Host and viral transcripts therefore shared one barcode/UMI space and required no post-hoc joining. The reference FASTA and GTF were SHA-256-pinned, and the build was confirmed identical to the hash recorded by Cell Ranger. Cell Ranger was configured to retain the position-sorted BAM files, which the viral quantification step reads, and to auto-detect chemistry (35 forced runs described above). The HPV52 contig used the canonical accession X74481.1 and contig integrity was verified before use (Technical Validation).

### Viral quantification

Viral expression was quantified directly from the BAM files with a custom, overlap-aware counter that complements the strain-level signal in the Cell Ranger matrices. Specific thresholds used were: (i) Reads were retained only at mapping quality ≥10. The aligner gives each read a mapping quality score. Uniquely placed reads score 255, and reads that fit several places score 3 or lower. We kept only reads with a score of 10 or higher. Because the eight HPV strains share similar gene sequences (Fig. 1d), reads from shared regions can fit several strains. Restricting analysis to uniquely mapped reads enables strain-level assignment. The filter discarded 0.07% of HPV reads cohort-wide (3,259 of ∼4.47M). (ii) Strandedness was automatically detected per sample (dominance ratio 0.75 over ≥50 viral reads, with a both-strand fallback). Because HPV genes are all sense-strand but map forward under 3′ chemistry and reverse under 5′ chemistry, while the cohort mixed both, a single global strand filter would exclude reads from every 5′ sample. (iii) UMIs were deduplicated per cell barcode and per gene, and counting was restricted to Cell Ranger-called cells, so transcripts in empty droplets do not inflate sample totals. (iv) Gene assignment was exon-aware. HPV has densely nested spliced open reading frames (E6* within E6, E8^E2 within E2); therefore exon-awareness was implemented as per-exon intervals tagged by gene. As a result, a read falling in one gene’s exon nested within another gene’s intron was credited to the correct feature. HPV genes were excluded from ambient-RNA tagging (below) because their zero-inflated, bimodal expression (near zero in almost all cells, very high in a few infected ones) violates the smooth-expression assumption of contamination models, so modelling them would subtract genuine viral signal ^40,41^. Sensitivity of sample-level HPV detection (≥1 overlap-aware viral UMI) was computed among the 103 author-reported HPV-positive atlas samples, binned by each sample’s median genes per cell and by its Cell Ranger sequencing saturation, with Wilson 95% confidence intervals per bin (Fig. 1e).

The sample-level HPV detection threshold classifies a sample as HPV-expression-positive when its profiled cells contain enough viral transcripts. It is defined by two thresholds, the number of cells with viral UMIs and the number of UMIs in each such cell. It measures viral transcription in the sequenced cells and does not depend on reported infection status. Three levels of stringency were assessed: at least 1 UMI (as in Puram *et al.* ^10^), at least 1 cell containing 2 or more UMIs, and at least 2 cells each containing 2 or more UMIs. Two viral-count datasets are provided; they represent distinct counting methods and should not be combined or used interchangeably within an analysis. The Cell Ranger counts (single assignment per read) are in the count matrices and the atlas. UMIs were counted per viral gene, a UMI overlapping several genes counted for each, and cell- and sample-level counts summed over genes. The overlap-aware counts are in the per-cell file *hpv_quant_cohort.csv,* which joins to the atlas on (*sample_id, cell_barcode*). Sample-level HPV-expression status was assigned using a permissive any-detection threshold (≥1 viral UMI), calibrated against author-reported HPV labels for 279 atlas samples in Technical Validation. This threshold captures samples with even minimal detectable viral transcription. For a more conservative call, the stricter rule- at least two cells, each with ≥2 viral UMIs found two samples with positive expression among the 176 author-negative atlas samples (specificity 98.9%), the tumours.

### Metadata harmonization

Per-sample metadata was reconciled from three sources that reported conflicting values: the NCBI SRA/BioSample stack, the GSA-Human depositor workbook and a manually curated author-reported metadata table prepared from individual studies. These sources were merged into a single schema of 32 reconciled fields spanning identity, tissue/site, demographics, HPV status, TNM staging, clinical covariates and assay metadata (Table 4). Harmonization prioritized curated values, with an explicit precedence order: manually reviewed/curated → manual author-reported / GSA depositor → NCBI SRA/BioSample → computed/measured. Canonical columns were added alongside the raw values. Any conflicts were resolved manually, and labels outside the vocabulary were left blank in the canonical columns rather than guessed (the raw columns keep the deposited values). HPV status was reconciled on two independent axes, a curated author-reported status and a measured viral-expression status. For the purpose of creation of this resource, we did not override author-reported labels based on our findings in their HPV expression values.

**Table 4.** Metadata schema (reconciled fields). The 505-row master table also includes QC and HPV measurement columns (est_cells, mean_reads_per_cell, median_genes_per_cell, hpv_pos_cells, hpv_total_umis, hpv_measured_status, hpv_concordance, audit fields).

| Group | Fields |
|---|---|
| Identifiers | sample_id, study_accession, geo_series, biosample, patient_id (de-identified, study-scoped label), donor_id (dataset-wide donor identifier), biosample_patient_id_raw (raw BioSample attribute) |
| Tumour / site | tissue_raw, tissue_category, primary_site, subsite |
| Demographics | sex, age, ethnicity, country |
| HPV | hpv_status (author-reported), hpv_expression_evidence, hpv_candidate_positive |
| Staging / clinical | t_stage, n_stage, m_stage, stage_group, smoking_status, alcohol_use, treatment_status |
| Assay / run | organism, instrument_model, library_strategy, chemistry, n_runs, total_spots, release_date |

### Integrated atlas construction

The atlas was built from a subset of 310 of the 388 samples using the *ScForge* downstream processing workflow (random seed 42 throughout). Per sample, cells were quality-controlled by adaptive thresholds computed on the log1p scale (5 median absolute deviations ^7^, a choice that avoids the vacuous and sometimes-negative lower bounds that linear-scale deviations produce on the high-RNA tumour and plasma-cell tail) with hard floors and ceilings (≥200 genes, ≥500 UMIs, ≤20% mitochondrial reads). Ambient RNA was tagged with *CellBender* ^40,42^. HPV genes were excluded from the ambient model and reattached uncorrected. Doublets were scored with *Scrublet* ^43^, and a further 1.5% of cells were removed (Fig. 1f,g). From 1,971,496 raw cells, 1,586,161 (80.45%) remained in the atlas (Table 5; Fig. 1f). The largest exclusion was the removal of 30 non-cancer samples (11.2%), followed by exclusions during quality control (7.7%) and doublet removal (1.5%). Counts were normalized to 10,000 per cell and log1p-transformed, and 3,000 highly variable genes were selected (*Seurat v3* flavour ^44^ on raw counts, batch key = sample) after removing mitochondrial, haemoglobin and *MALAT1* genes; dimensionality was reduced to 50 principal components with a 30-nearest-neighbour graph ^45^.

**Table 5.** Cell attrition through the downstream pipeline.

| Stage | Cells | Removed |
|---|---|---|
| Raw (Cell Ranger) | 1,971,496 |  |
| After quality control (QC) | 1,819,687 | 151,809 (7.7%) |
| After non-cancer-sample exclusion (28 of 30 samples) | 1,616,314 | 203,373 (11.2%) |
| After doublet removal | 1,592,283 | 24,031 (1.5%) |
| Merged (final atlas) | 1,586,161 | 6,122 (0.4%) |

Batch integration was run with two methods, *scVI* ^46^ and *Harmony* ^47^ using sample as the batch key. *Harmony* was used for subsequent analyses (*X_integrated*) based on the weighted score and visual inspection of the clusters (60% batch mixing, 40% structure; batch mixing 0.817 vs 0.715). When compared to the scIB benchmark (60% biological conservation, 40% batch) ^48^, scVI was ranked first (weighted score 0.627 vs 0.373). We retained both embeddings in the atlas (*X_harmony, X_scVI*). Cells were clustered with Leiden ^49^ over a resolution sweep {0.3, 0.5, 0.8, 1.0, 1.5, 2.0}, selecting the finest resolution whose smallest cluster exceeded 0.1% of cells and whose mean silhouette ^48^ exceeded 0.05. The final selection used the global-silhouette-max (resolution 0.3).

Cells were annotated by two voters (coarse Cohen’s κ = 0.869 over the 1,289,862 cells both voters labeled), marker-gene scoring ^50^ and *CellTypist* ^51^ with a tissue-matched custom HNSCC model. Unlike a built-in immune-only model, the custom HNSCC model classified the non-immune compartments as well. The two voter labels were mapped to a shared coarse ontology before voting and reconciled into a consensus with per-cell confidence tiers. Immune cells were further resolved into level-2 subtypes. Within each consensus immune compartment (T cell, NK, B cell, myeloid, or mast), cells were subclustered using the scVI embedding (30-nearest-neighbour graph; Leiden resolution 1.0). Each subcluster was assigned the candidate subtype whose marker genes had the highest mean log-normalised expression (candidate subtypes and markers are listed in the code repository). We summarised how well each subtype’s defining marker distinguished it from other cells in its compartment using a one-versus-rest AUROC. Because the marker was also used to assign the subtype, this measure reflects internal coherence rather than independent validation.

The full-cohort UMAP ^52^ was rendered with a dense neighborhood graph (50 neighbours). After quality control, the atlas comprises 1,586,161 cells from 310 samples (Fig. 1a, 2a–d). Per-stage cell attrition is reported in Table 5. Allele-aware CNV malignant-cell calling (*Numbat*) ^53,54^ was run on a 12-sample, epithelial-rich validation panel to separate malignant from normal epithelium (Technical Validation). The atlas carries the resulting *malignant_call* for those samples and leaves it unset elsewhere, with cohort-wide calling available in the pipeline.

### Ethics and data reuse

HNSCope standardized previously published, de-identified human HNSCC scRNA-seq data from raw FASTQ files. Each contributing primary study obtained the requisite institutional ethics/IRB approval and patient informed consent for the generation and public deposition of its data, as documented in the respective publications (Supplementary Data 1). The raw FASTQ and BAMs were not republished as they could be obtained from the original repository. *ScForge* released derived outputs, referencing source accessions. GSA-Human (HRA003921) data were also included, with access governed by the archive’s request-based academic access procedures.

### Data Records

All processed records are deposited at Zenodo, and the pipeline source code could be obtained from GitHub.

#### Primary records

(1) *Harmonized count matrices*, 388 per-sample *Cell Ranger 9.0.1* outputs, each comprising a filtered feature-barcode matrix (Matrix Market triplet) and a raw matrix (HDF5 v3) aligned to the hybrid reference, so that human genes and the eight HPV contigs’ genes share one feature space. The median number of cells was 3,985 per sample (range 122–34,870; no sample contained fewer than 100 cells). (2) *Sample metadata*, the file metadata.tsv (388 rows × 53 columns) with a machine-readable column dictionary (COLUMN_DICTIONARY.md) defining each field and its controlled vocabulary, plus a 505-row master table carrying additional QC, HPV and audit columns. (3) *HPV quantification*, a per-cell, per-gene viral UMI table (*hpv_quant_cohort.csv*) keyed on (*sample_id, cell_barcode*), and a cohort summary (*hpv_final_stats.json*) covering all eight strains.

#### Secondary record

*Integrated atlas*, the file *final_atlas.h5ad* (AnnData/HDF5; 310 samples; 1,586,161 cells; ∼44 GB). The cell index is the 10x barcode and *obs[’sample_id’]* is the join key to *metadata.tsv* and to the per-cell HPV table. The keys most commonly used to reproduce the analyses are the primary cell-type label *obs[’consensus_label’]*, the consensus tier *obs[’confidence’]*, the *CellBender*-decontaminated ^40^ and raw count layers - *layers[’decontaminated’]* and *layers[’counts_raw’]* (HPV columns are raw and uncorrected), and the embeddings *obsm[’X_harmony’]* ^47^ and *obsm[’X_scVI’]* ^46^ (both integrations retained; *obsm[’X_integrated’]* aliases the selected Harmony embedding) plus *obsm[’X_pca’]* and *obsm[’X_umap’]* (full-cohort UMAP). The *obs[’malignant_call’]* contains the Numbat copy-number variation (CNV) detection call ^53^. The complete object schema is in Table **6**.

**Table 6.**
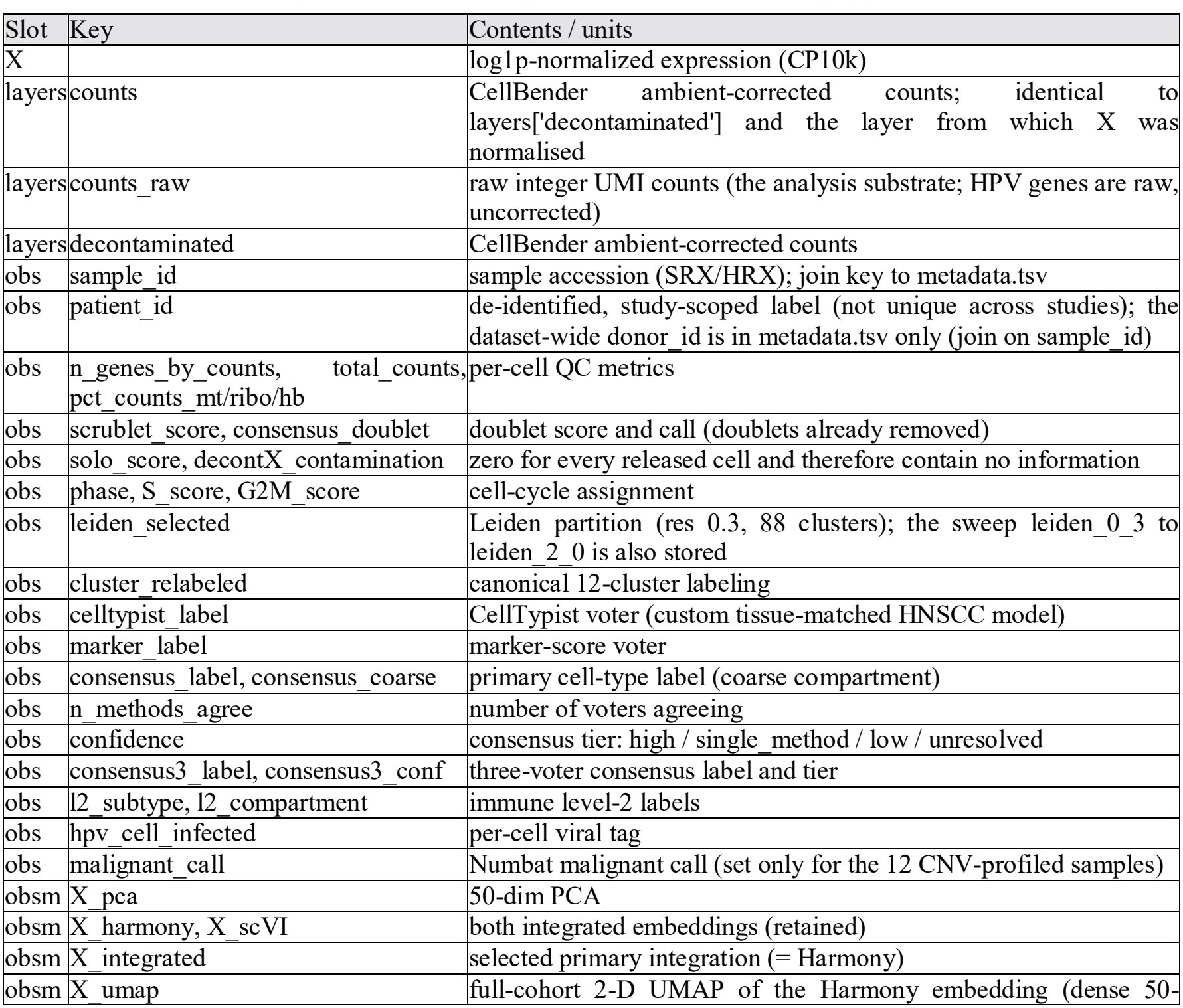
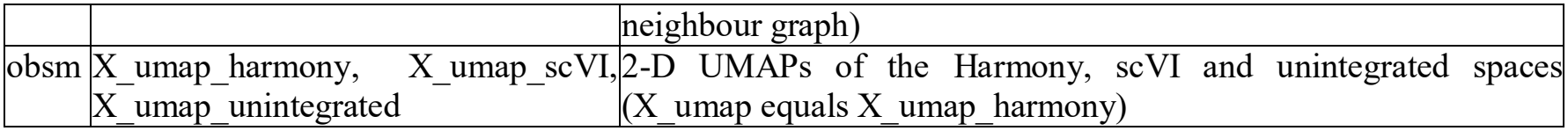
Integrated atlas (AnnData) object schema. final_atlas.h5ad, AnnData/HDF5; 1,586,161 cells × genes (including the genes of the eight HPV contigs in var). The cell index comprises the 10x barcode, which is used to join the data to sample metadata via obs[’sample_id’].

| Slot | Key | Contents / units |
|---|---|---|
| X |  | log1p-normalized expression (CP10k) |
| layers | counts | CellBender ambient-corrected counts; identical to layers['decontaminated'] and the layer from which X was normalised |
| layers | counts_raw | raw integer UMI counts (the analysis substrate; HPV genes are raw, uncorrected) |
| layers | decontaminated | CellBender ambient-corrected counts |
| obs | sample_id | sample accession (SRX/HRX); join key to metadata.tsv |
| obs | patient_id | de-identified, study-scoped label (not unique across studies); the dataset-wide donor_id is in metadata.tsv only (join on sample_id) |
| obs | n_genes_by_counts, total_counts, pct_counts_mt/ribo/hb | per-cell QC metrics |
| obs | scrublet_score, consensus_doublet | doublet score and call (doublets already removed) |
| obs | solo_score, decontX_contamination | zero for every released cell and therefore contain no information |
| obs | phase, S_score, G2M_score | cell-cycle assignment |
| obs | leiden_selected | Leiden partition (res 0.3, 88 clusters); the sweep leiden_0_3 to leiden_2_0 is also stored |
| obs | cluster_relabeled | canonical 12-cluster labeling |
| obs | celltypist_label | CellTypist voter (custom tissue-matched HNSCC model) |
| obs | marker_label | marker-score voter |
| obs | consensus_label, consensus_coarse | primary cell-type label (coarse compartment) |
| obs | n_methods_agree | number of voters agreeing |
| obs | confidence | consensus tier: high / single_method / low / unresolved |
| obs | consensus3_label, consensus3_conf | three-voter consensus label and tier |
| obs | l2_subtype, l2_compartment | immune level-2 labels |
| obs | hpv_cell_infected | per-cell viral tag |
| obs | malignant_call | Numbat malignant call (set only for the 12 CNV-profiled samples) |
| obsm | X_pca | 50-dim PCA |
| obsm | X_harmony, X_scVI | both integrated embeddings (retained) |
| obsm | X_integrated | selected primary integration (= Harmony) |
| obsm | X_umap | full-cohort 2-D UMAP of the Harmony embedding (dense 50-neighbour graph) |
| obsm | X_umap_harmony, X_umap_scVI, X_umap_unintegrated | 2-D UMAPs of the Harmony, scVI and unintegrated spaces (X_umap equals X_umap_harmony) |

### Technical Validation

#### Cohort composition, completeness & annotation

The atlas comprises 310 samples from 173 patients and 12 studies (Fig. 2), with per-sample yield consistent with droplet scRNA-seq ^37^ (median 3,843 cells; range 143–23,565; none below 100 cells). The barcode-rescue rule that recovered borderline libraries was validated by the bimodal separation above (true-10x 0.562–0.961 versus bulk 0.000–0.016; 27/27 true-10x recovered, 0/101 false rescues) (Fig. 1b). By primary site, 146 samples were from the oral cavity, 105 from the oropharynx, 38 from the larynx, 18 from the oral cavity or oropharynx and 3 from the hypopharynx. Original study-author labeled HPV-positive samples were concentrated in the oropharynx (83 of 105) and the oral cavity or oropharynx group (18 of 18), with 2 of 146 in the oral cavity, none of the 3 hypopharyngeal samples and none of the 7 labelled laryngeal samples (Fig. 2a). Tumour tissue accounted for 194 samples (63%), followed by blood or PBMC (44, 14%), adjacent normal tissue (40, 13%), lymph-node metastasis (27, 9%) and pre-malignant lesions (5, 2%) (Fig. 2b). Studies differed in HPV composition, specimen mix, sequencing platform, 10x kit and the number of repeat samples per donor (Fig. 2c). Completeness of the eleven author-reported annotation fields ranged from 310 samples for primary site to 44 for stage group, and the most frequent field combination, shared by 107 samples, included every field except stage group (Fig. 2c,d).

**Figure 2.**
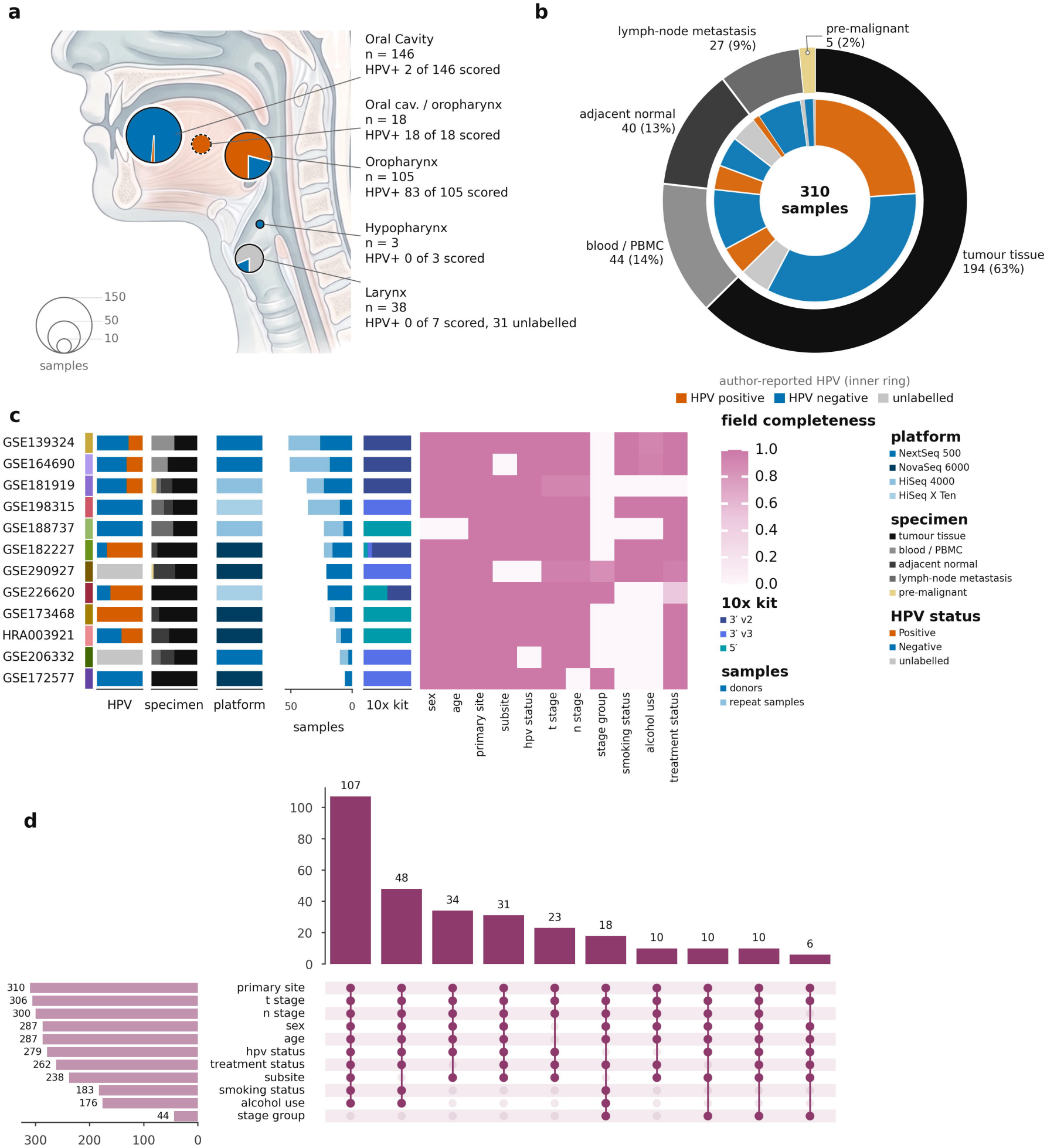
Overview of the resource. 310 samples from 173 patients and 12 studies, described by site, specimen, study and author-reported annotation. All counts are scoped to the released atlas. (a) Primary site of the 310 samples on a sagittal illustration. Wedge area is the number of samples and pie-slice colour indicates the author-reported HPV status (positive: vermillion, negative: blue, unlabelled: grey). (b) Specimen type (inner ring) and the author-reported HPV label of the donor within each specimen type (outer ring). (c) One row per study, ordered by sample count, with the study’s colour code as used in Figures 3, 6 and 7: HPV status, specimen type, sequencing platform, samples (dark, patients; light, repeat samples from the same donor), 10x kit (3′ v2, 3′ v3, 5′), and the completeness of eleven author-reported annotation fields (colour, fraction of the study’s samples with a value). (d) An UpSet plot represents the metadata completeness for major author-reported fields. The plot shows the ten fields combinations among the eleven fields (set sizes at left, 310 down to 44 for stage group) that are shared by at least six samples.

The atlas was immune-rich (Fig. 3a,b). T cells (35.9%) dominated, with substantial myeloid (13.5%), B/plasma (12.4%) and fibroblast (9.2%) compartments, an epithelial fraction of 16.0%, and NK (5.5%), endothelial (4.3%), mast (0.9%) and pericyte (0.1%) populations (Table 7). Only 2.4% of cells were classified as “Unresolved”, substantially fewer than with immune-only annotation. This reflected the tissue-matched HNSCC model’s ability to classify non-immune compartments directly rather than abstain. Cell annotations were assigned by consensus, and each cell received a confidence tier and 72.8% were classified with high confidence. The *CellTypist* ^51^ and marker-score voting method agreed on the coarse compartment for 89.5% of the cell labels (Cohen’s κ = 0.869; Fig. 3c), and agreement increased with the per-cell marker score (Fig. 3d), providing an internal consistency metrics to compare and validate. The two-method agreement varied by compartment, being high for endothelial (0.89), fibroblast (0.85) and B (0.82) cells but lower for NK (0.50) and epithelial (0.60) cells, and the tiny pericyte compartment (0.1% of cells) showed no agreement (Fig. 3b), so these should be treated as low-confidence (Table 7). Per-cell study-mixing entropy and the author-reported HPV status of each cell’s sample are shown on the same embedding (Fig. 3e,f), and canonical marker expression by compartment in Fig. 3g.

**Figure 3.**
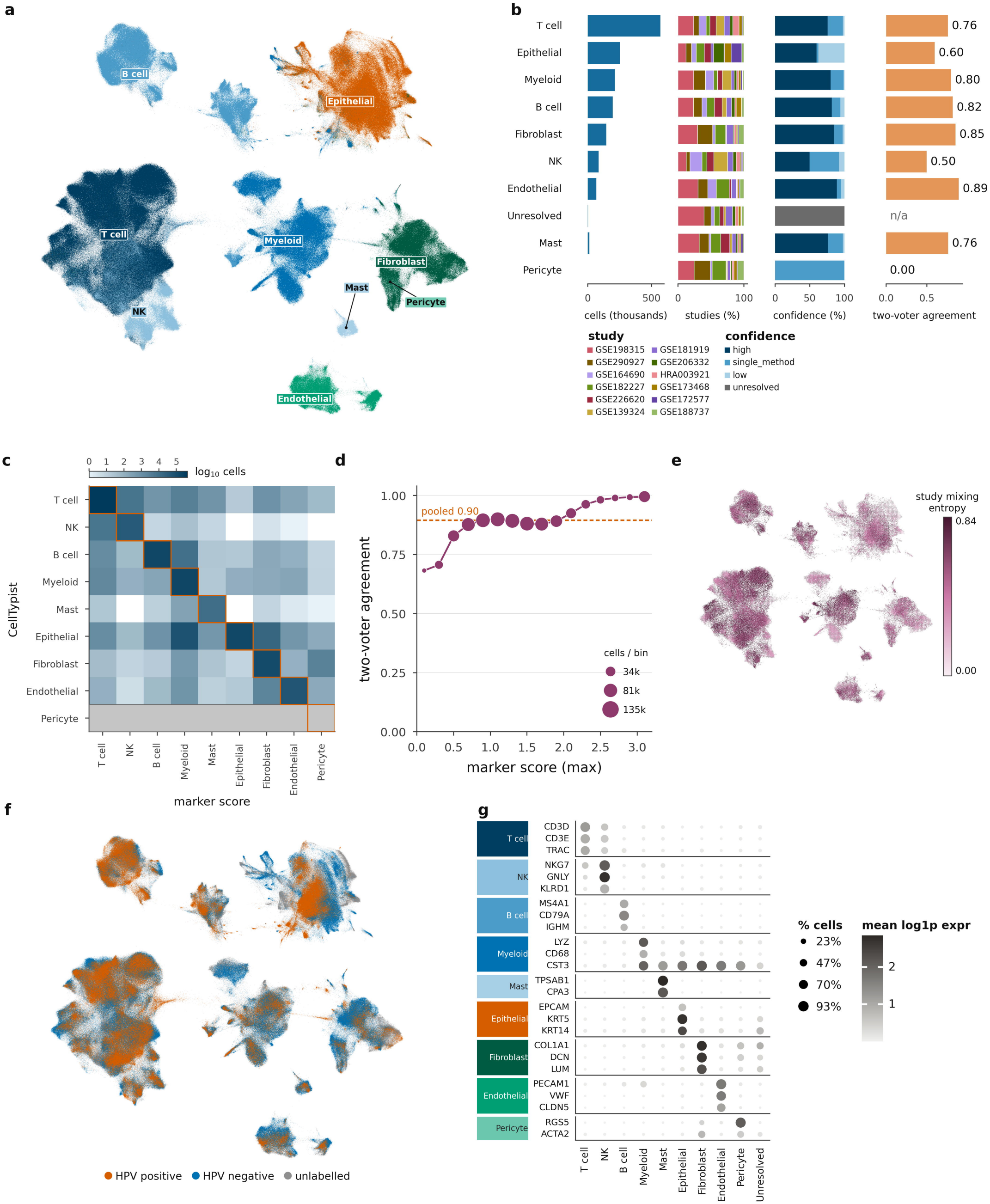
The integrated atlas. Compartment structure, batch mixing and annotation agreement across 1,586,161 cells from 310 samples and 12 studies. (**a**) scVI ^46^ UMAP of the 1,552,042 cells with coordinates, coloured by consensus compartment (blue, immune; vermilion, epithelium; green, stroma; grey, Unresolved). Pericytes are labelled using the marker-based score only. (Fig. 7). The 3,458 “Unresolved” cells with UMAP coordinates are drawn but unlabelled. Colour follows the lineage families used throughout the figures: blues for immune compartments, vermilion for epithelium, greens for stroma, grey for Unresolved. (**b**) Per-compartment consensus annotation by both annotation methods (CellTypist ^51^ and marker scoring), ordered by total agreed cell count. Columns show study composition, confidence tier of the annotated labels, and overall agreement between the two annotators behind the consensus. Agreement is not applicable for Unresolved, whose cells are unlabelled by both annotators. Pericytes were identified by marker scoring only, and approximately 2,800 marker-called pericytes were labelled as Fibroblast by CellTypist and therefore assigned a disagreement score of 0. (**c**) Confusion between the two annotators for the 1,289,862 cells labelled by both (log10 cells; rows CellTypist, columns marker score). Pericyte annotation disagreements are shown in grey. Observed agreement 0.895, Cohen’s kappa 0.869. (**d**) Calibration of the marker score. Two-annotator agreement in 16 bins of maximum marker score (0 to 3.2; bins under 500 cells omitted). Dot area shows cells per bin and dashed line is pooled agreement (0.90). (**e**) Study-mixing entropy for 293,559 subsampled cells. Shannon entropy of study membership among the 30 nearest neighbours in scVI space, normalised by log(12), so 1 means the 12 studies are evenly mixed; colour is the mean per bin (colour bar, 2nd to 98th percentile, 0.00 to 0.84). (**f**) The same cells coloured by the author-reported HPV status (positive, negative, unlabelled) of their sample of origin. (**g**) Canonical markers (rows, by lineage) in each compartment (columns, same order). Dot area shows percentage of cells and the gradient shows the mean log1p raw count.

**Table 7.** Atlas compartment composition, confidence tiers and per-compartment annotation agreement (1,586,161 cells). Per-class agreement between the operative voters (celltypist_coarse vs marker_coarse), by coarse compartment. The aggregate Cohen’s κ was 0.869 (89.5% agreement across 1,289,862 cells labeled by both voters).

| Compartment | Cells | % | Agreement | Confidence tier | Cells | % |
|---|---|---|---|---|---|---|
| T cell | 569,129 | 35.9 | 0.76 | high | 1,154,801 | 72.8 |
| Epithelial | 253,166 | 16.0 | 0.60 | single_method | 258,722 | 16.3 |
| Myeloid | 213,419 | 13.5 | 0.80 | low | 135,061 | 8.5 |
| B cell | 196,525 | 12.4 | 0.82 | unresolved | 37,577 | 2.4 |
| Fibroblast | 145,502 | 9.2 | 0.85 |  |  |  |
| NK | 86,478 | 5.5 | 0.50 |  |  |  |
| Endothelial | 68,680 | 4.3 | 0.89 |  |  |  |
| Unresolved | 37,577 | 2.4 | n/a |  |  |  |
| Mast | 14,244 | 0.9 | 0.76 |  |  |  |
| Pericyte | 1,441 | 0.1 | 0.00 |  |  |  |

### HPV quantification

#### Hybrid genome reference and strain verification

As a standing quality-control step, every HPV contig was verified by sequence comparison and open-reading-frame translation. The HPV18 and HPV52 contigs matched their canonical sequences by BLAST identity ^55^ (HPV52 was 100% identical to X74481.1, 7,942 bp, and only 65.05% identical to HPV16 across the genome (72.53% in L1); HPV18 was 99.87% identical to canonical HPV18 and 79.46% (81.69% in L1) to its nearest relative HPV45); the HPV16 contig matched its canonical reference by *k*-mer similarity (Jaccard 0.955) ^56^. Each contig was translated to confirm the protein sequence corresponding to its assigned strain, and the reference FASTA hash was byte-identical to the value recorded in the Cell Ranger reference build. In the atlas, viral expression was overwhelmingly HPV16-dominant (Fig. 4a). HPV16 accounted for 628,924 of 643,592 total viral UMIs (97.7%, Fig. 4a), HPV33 and HPV35 were each dominant in a single sample, HPV45 appeared as a single trace UMI, and HPV18, HPV31, HPV52 and HPV58 were detected at exactly zero UMIs in called cells.

**Figure 4.**
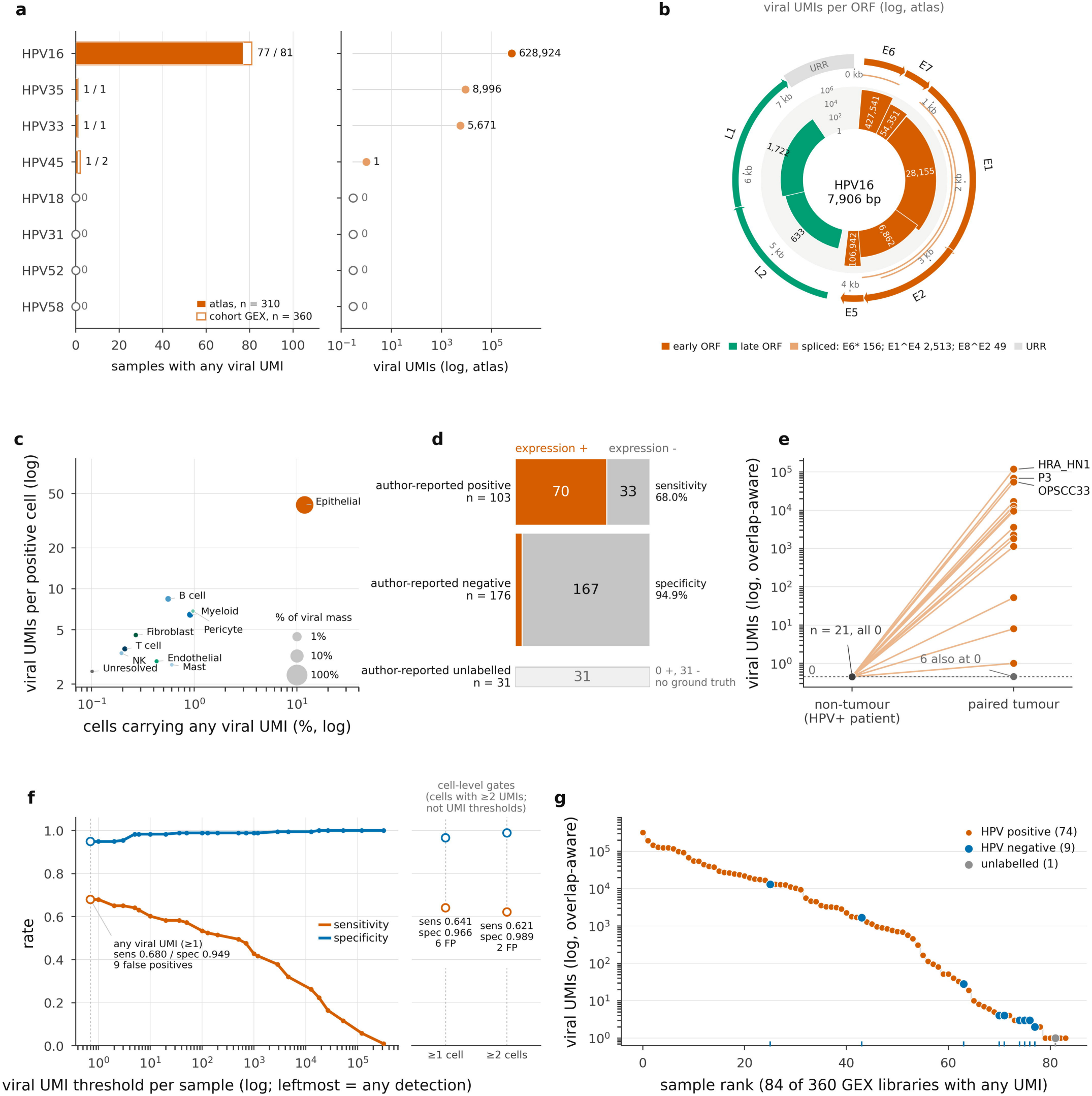
HPV quantification. Viral reads were quantified per cell against eight HPV genomes; HPV16 accounts for 97.7% of viral mass and is confined to epithelium. Panels a and b use the atlas counts (Cell Ranger, single assignment; 310 samples). Panels c-g use the overlap-aware quantifier (each read credited to every open reading frame it overlaps; per-sample totals about 3.1 times higher). e and g cover the 388-sample processing cohort and c, d and f the atlas (c, its cells; d, all 310 samples; f, the 279 samples with an author-reported label). (**a**) Left, Samples with any viral UMI per strain in the atlas (filled, n = 310) and the processing cohort (outline, n = 360 gene-expression libraries). Right, atlas UMIs per strain (log scale). (**b**) HPV16 genome (7,906 bp) ^39^ with its seven open reading frames, three spliced products and the upstream regulatory region; bars show atlas UMIs per open reading frame (E6 427,541 to L2 633), summing with the spliced products to 628,924. (**c**) For each compartment of the atlas cells, percentage of cells with any viral UMI (x, log) against UMIs per positive cell (y, log). Epithelial cells account for 97.7% of viral UMIs; other compartments have 0.1 to 1.0% positive cells with 2 to 8 UMIs, consistent with ambient carry-over and doublets. (**d**) Author-reported status against measured expression for the 310 atlas samples; sensitivity 70 of 103 (68.0%), specificity 167 of 176 (94.9%); the unlabelled row (bottom) has no author-reported ground truth. (**e**) 21 non-tumour samples from author-reported HPV-positive patients, each paired with a tumour sample from the same donor. All 21 carry zero viral UMIs, 15 paired tumours are virus-positive and 6 are zero. (**f**) Sensitivity and specificity of sample-level detection against author-reported status as the viral UMI threshold varies (279 labelled samples). Open circles indicate three thresholds evaluated on the same samples: any detection, shown at the curve’s first point (sensitivity 0.680, specificity 0.949; 9 false positives), and two cell-level thresholds shown in the side column. These count cells with at least 2 UMIs, rather than total sample UMIs: at least 1 such cell (sensitivity 0.641, specificity 0.966; 6 false positives) and at least 2 such cells (sensitivity 0.621, specificity 0.989; 2 false positives). (**g**) Viral UMIs for the 84 gene-expression libraries with any viral read, ranked, coloured by author-reported HPV status (74 positive, 9 negative, 1 unlabelled).

We then assessed the absence of HPV18 and HPV52 using four independent analyses (Fig. 4). (i) *Positive controls.* We divided each genome into synthetic reads matching 10x read lengths and found that absent-strain reads were 100% uniquely mappable at lengths of 91–150 bp (Fig. 1d). Mapping coverage declined only below approximately 50 bp, shorter than reads produced by 10x, suggesting that a truly positive sample would likely be detected. (ii) *Non-circular alignment evidence.* An orthogonal *blastn* of the HPV16 reads (15,478 reads) returned HPV16 as the unique best hit for 100% of reads with zero ambiguous assignments. Zero reads mapped to the HPV52/HPV31 contigs across all 388 BAMs. The reads on the HPV18 contig fell outside Cell Ranger-called cells and were excluded as ambient signal by the cell-barcode filter. (iii) *Epidemiology.* HPV18 accounts for ∼2.8% of HPV-positive oropharyngeal carcinomas in a global meta-analysis ^57^. We found no HPV18 or HPV52 among the 84 samples with measured HPV expression, and the 95% upper bound on the prevalence of each strain was 3.50%. This was consistent with the published rate, making a zero plausible. Furthermore, genotype clustered by cohort, so the effective sample size was smaller than 84 and the bound was optimistic. Other non-HPV16 strains (HPV33, HPV35) were detected in single samples, so the pipeline resolved strains at this prevalence (Fig. 4a). (iv) *Origin.* The one source cohort that genotyped multiple high-risk types by RT-PCR (GSE182227) ^10^ detected HPV16 in 11 of 12 and all other types at zero, and no source study reports an HPV18/52-positive sample. The single retained limitation was chemistry-intrinsic. HPV18 integration occurs in most HPV18-positive cervical cancers ^15^ and may shift its transcription onto host polyadenylation, reducing 3′ capture ^58,59^, so the absence was scoped to measured viral transcription in profiled cells rather than patient genotype.

#### Viral oncogene programme and tropism

The recovered HPV16 signal recapitulated the biology of transforming infection, with the early genes abundant and the late capsid genes nearly silent (Fig. 4b; E6 427,541 ≫ E7 54,351 ≫ … ≫ L1 1,722, L2 633). The oncogene-dominant, capsid-suppressed pattern is characteristic of a transforming, non-productive viral state ^14,18,60^. The early-over-late contrast was robust to capture position, since it spanned more than two orders of magnitude (E6 427,541 and E7 54,351 UMIs against L1 1,722 and L2 633). Within the early region, counts depend on distance from the 3′ end (E5 outranked E7 for this reason), so we did not read their order as relative gene activity.

When the per-cell viral counts were joined to the atlas annotations, viral expression was overwhelmingly epithelial-tropic (Fig. 4c). Epithelial cells accounted for 97.7% of viral UMIs. The other 2.3% (29,760 UMIs) were spread across immune and stromal cells, with no compartment above 1%, consistent with ambient viral RNA and doublets ^61^ rather than infection of these cells. This provided a more specific interpretation than earlier immune-scoped annotations, because the tissue-matched HNSCC model resolved the malignant epithelial cells that an immune-only model left unlabeled ^51,62^. The paired tumour/adjacent-normal structure of the GSA cohort provided an internal control: the adjacent-normal sample HRX659737 had 0 viral UMIs, whereas its paired tumour HRX659735 had 117,700 UMIs across 14.99% of cells.

#### HPV detection threshold and metadata concordance

Each cohort sample fell into exactly one of eight mutually exclusive classes of concordance between author-reported HPV status and measured viral expression by *scForge*, which summed to the 388 processed samples (**Table 8**). Author-reported metadata (each manually verified) and measured HPV status agreed for 242 samples (168 both-negative, 74 both-positive), 237 of them in the atlas (167 both-negative, 70 both-positive; Fig. 4d). A further 21 samples constituted the resource’s built-in negative control: all 21 came from patients with author-reported HPV-positive status, but the sequenced material was non-tumour (14 blood or PBMC, 7 adjacent normal tissue), and every one of the 21 carried exactly zero viral UMIs (Fig. 4e). Because HPV resides in tumour epithelium, the absence of virus in blood and adjacent normal tissue from an HPV-positive patient is the biologically expected result. ^3^ All 21 of these patients also contributed a tumour sample, and virus was detected in 15 of those tumours, giving a within-donor contrast. For example, HRX659737 (adjacent normal) had 0 viral UMIs and its paired tumour HRX659735 had 117,700, SRX10694780 had 0 against 68,059 in SRX10694794, and SRX11787947 had 0 against 54,154 in SRX11787946 (overlap-aware counts). Detection of viral signal in the tumour but not in the same donor’s non-tumour tissue, supported the interpretation that the layer measures genuine infection rather than index hopping ^63^, ambient carry-over or a systematic artefact. Of the remaining samples, 27 were author-reported positive with no captured viral expression (absence of evidence, above). 9 were author-reported negative with viral expression, 7 of them with trace expression (2–28 UMIs in 0.01–0.08% of cells, at the level the any-detection threshold is expected to produce) and 2 with strong expression (HRX659741, 13,145 UMIs in 6.6% of cells; HRX659757, 1,683 UMIs in 1.1%). 61 carried no author-reported HPV label (60 measured-negative; one expression-positive carried one viral UMI); 28 were T-cell receptor or V(D)J libraries. They were processed through the same pipeline, but TCR/V(D)J capture only receptor transcripts and not the whole transcriptome ^64^, so they were not included in the final atlas.

**Table 8.** Concordance between author-reported HPV status and measured viral expression. Each sample falls into exactly one class. Measured status is positive with at least one overlap-aware viral UMI.

| Concordance class | Processing cohort (n = 388) | Atlas (n = 310) |
|---|---|---|
| Both negative | 168 | 167 |
| Both positive | 74 | 70 |
| Author-positive, no viral expression | 27 | 12 |
| Author-negative, viral expression | 9 | 9 |
| Non-tumour material from author-positive patients (expected negative) | 21 | 21 |
| No author label, measured negative | 60 | 31 |
| No author label, measured positive | 1 | 0 |
| TCR/V(D)J library (not scored) | 28 | 0 |
| Total | 388 | 310 |

We benchmarked the sample-level detection threshold on viral UMIs against author-reported HPV status in the 279 labelled samples of the atlas (103 positive, 176 negatives; Fig. 4d). Fig. 4f gives sensitivity, specificity and false-positive count at three thresholds of increasing stringency. As the threshold tightens from any viral UMI to at least 2 cells with at least 2 UMIs each, specificity rose from 94.9% to 98.9% (9 false positives to 2) and sensitivity fell from 68.0% to 62.1% (Fig. 4f). Seven of the nine false positives at the any-detection threshold were indistinguishable from trace true positives by UMI magnitude but were separable by cell support, supporting cell-level handling of ambient signal rather than tightening the sample threshold ^61^. The other two passed every tested threshold. Clinically, HPV-positive tumours may carry no viral UMIs in their captured cells when few tumour-epithelial cells are profiled or the integrated virus is transcriptionally quiet ^18^. Across the full cohort, 149 samples were author-reported HPV-positive, and 74 of the 122 carried a viral UMI. In all, 84 gene-expression libraries carried at least one viral UMI (Fig. 4g). Study metadata and expression status agreed for the large majority of samples and were discordant asymmetrically. The dominant discordant class was author-reported positive samples with no captured viral expression, a pattern likely reflecting an absence of transcriptional evidence. The converse, a negative label with expression present, was rare (9 samples, including the two tumours above) and was marked for task-specific pre-processing review rather than bulk relabeling or discarding.

### Annotation reliability

Because the consensus drew on overlapping marker and *CellTypist* signals, we provide both internal-consistency checks and independent evidence.

#### Internal consistency

A leave-one-study-out label transfer ^62^, training on eleven studies and predicting the held-out twelfth, reproduced the consensus compartment at a median across-study accuracy of 0.934 (Fig. 5a; range 0.91–0.96; macro-F1 0.74–0.87, lower because abundant compartments carried the accuracy and rare compartments such as pericyte were weak). The canonical compartment markers separated their own compartment with AUROC ≥ 0.8 for all nine coarse types (Fig. 3g, 5b). Both metrics were scored against the consensus labels, which were derived from the overlapping markers and classifier, providing evidence that the labels were internally consistent.

**Figure 5.**
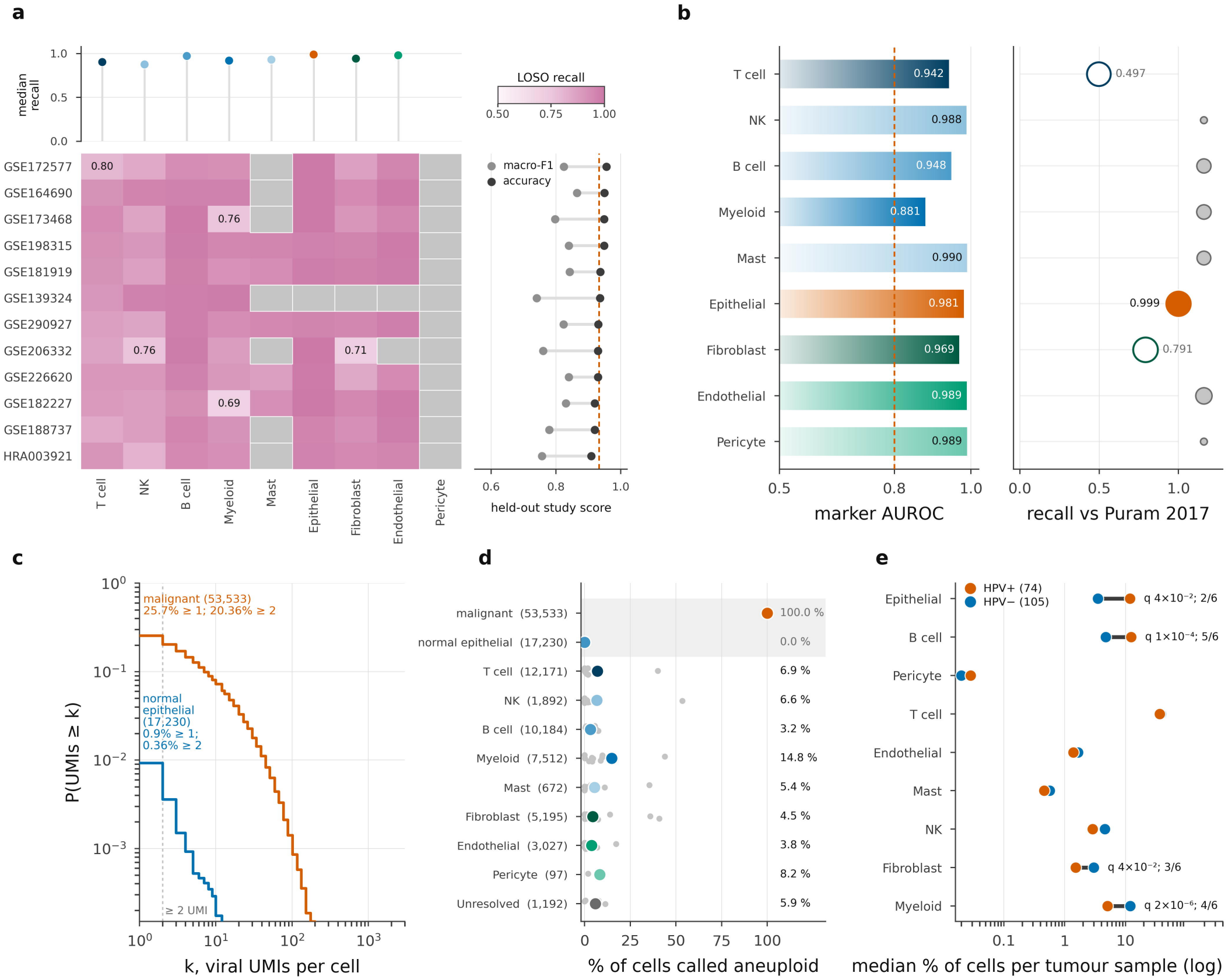
Technical validation and reliability. The compartment labels are consistent when assessed against independently annotated data. The top row shows internal consistency; the bottom row shows three readouts that are independent of label generation (viral reads, copy number, and HPV status). (a) Leave-one-study-out recall of a classifier trained on 11 studies for each held-out study (rows ordered by accuracy) and compartment (columns). Cells with <500 true cells are grayed. Values <0.80 are printed. Margins: median recall per compartment (top) and per-study accuracy (dark) and macro-F1 (light) (right). Dashed line: median accuracy 0.934. (b) Left, one-versus-rest AUROC of the best canonical marker set per compartment. All nine exceed 0.8 (lowest, myeloid 0.881). Right, recall of label transfer from Puram et al. (2017; Smart-seq2, 5,559 cells) ^30^ scored against Puram-independent marker labels in a 250,000-cell atlas subsample; dot area shows Puram reference cells. Only epithelial (0.999, filled) is validated; fibroblast (0.791) and T cell (0.497) are unstable across reruns (rings); other classes (gray) lack reference cells. (c) Fraction of cells with ≥k viral UMIs against k (log-log) for malignant (53,533 cells of 112,705 sampled) and normal epithelial (17,230) cells. At k = 1, 25.7 versus 0.9%; the dashed line marks the released infection flag (≥2 UMIs; 20.36 versus 0.36%). (d) Allele-aware copy-number calls (*Numbat*) on 112,705 sampled cells from 12 samples. Percentage of cells per class called aneuploid, pooled (large dots) and per sample (gray). Malignant and normal epithelial cells are 100 and 0% by construction (grayed). The 3.2 to 14.8% in non-epithelial classes estimates the false-positive rate. (e) Median percentage of a sample’s cells per compartment (log scale) in HPV-positive (vermillion, 74) and HPV-negative (blue, 105) tumour-tissue samples; lymph-node metastases excluded. Mann-Whitney U per compartment, Benjamini-Hochberg corrected over nine. q is printed for the four significant shifts, with the number of the six eligible studies (at least three tumours per status) shifting the same way. B cells are enriched in HPV-positive tumours (12.4 versus 4.7%, q = 1 × 10□□, 5 of 6 studies) and myeloid cells depleted (5.1 versus 12.0%, q = 2 × 10□□, 4 of 6), as reported for B cells ^19^. Fibroblasts (1.5 versus 3.0%; 3 of 6 studies) and epithelium (11.9 versus 3.5%; 2 of 6 studies) shift less consistently (both q = 4 × 10 ²)

#### Independent evidence

Against the external Puram 2017 cohort ^30^ (SmartSeq2 ^65^, not a part of this atlas cohort), cross-platform label transfer recovered the epithelial compartment at 0.999 recall (Fig. 5b) scored against the Puram-independent marker labels. In the 12-sample CNV-profiled panel (Fig. 5c) this tropism resolved to the malignant cells specifically, with 96.9% of HPV-infected cells *Numbat*-called malignant (0.6% normal epithelial), a 35.0-fold per-cell enrichment over non-malignant cells (odds ratio 43.7), with viral UMI density two orders of magnitude higher in malignant than in normal epithelium (2.45 vs 0.019 per cell), a transition from compartment-level to cell-state-level localization that used only the orthogonal CNV and viral-read signals. The 12-sample *Numbat* panel and the per-cell HPV quantification, both orthogonal to the marker/*CellTypist* labels, independently localized malignancy and infection (above; Fig. 5c,d). Author-reported HPV status, which does not depend on the annotation, separated tumour composition, with B cells enriched and myeloid cells depleted in HPV-positive tumours (Fig. 5e). The full validation suite and with per-experiment pass/fail thresholds is in the code repository.

### Per-cell fields and immune subtypes

Immune cells were further resolved into level-2 subtypes for ∼1.08M cells (l2 subtype, l2 compartment; Fig. 6a,b), where CD8, Treg, B, plasma and pDC subtypes separated most clearly by their defining markers (one-versus-rest AUROC 0.79–0.94; Fig. 6c), CD4, exhausted CD8 and the other myeloid subtypes less so, and NK resolved to a single subtype and mast cells had one by marker design. Defining-marker expression for each level-2 subtype is shown in Fig. 6d. A resolution of 0.3 (88 Leiden clusters) was selected using the global-silhouette-max fallback. The selected partition comprised 12 clusters containing 98.7% of cells; the remaining 76 clusters were micro-clusters, with a median size of 61 cells (range, 11 to 282,457 across all 88 clusters). The resolution sweep and cluster sizes are shown in Fig. 6e. The per-cell viral counts are shown on the embedding (Fig. 6f), per-sample quality metrics by study in Fig. 6g, and the coverage of each released per-cell field by study in Fig. 6h.

**Figure 6.**
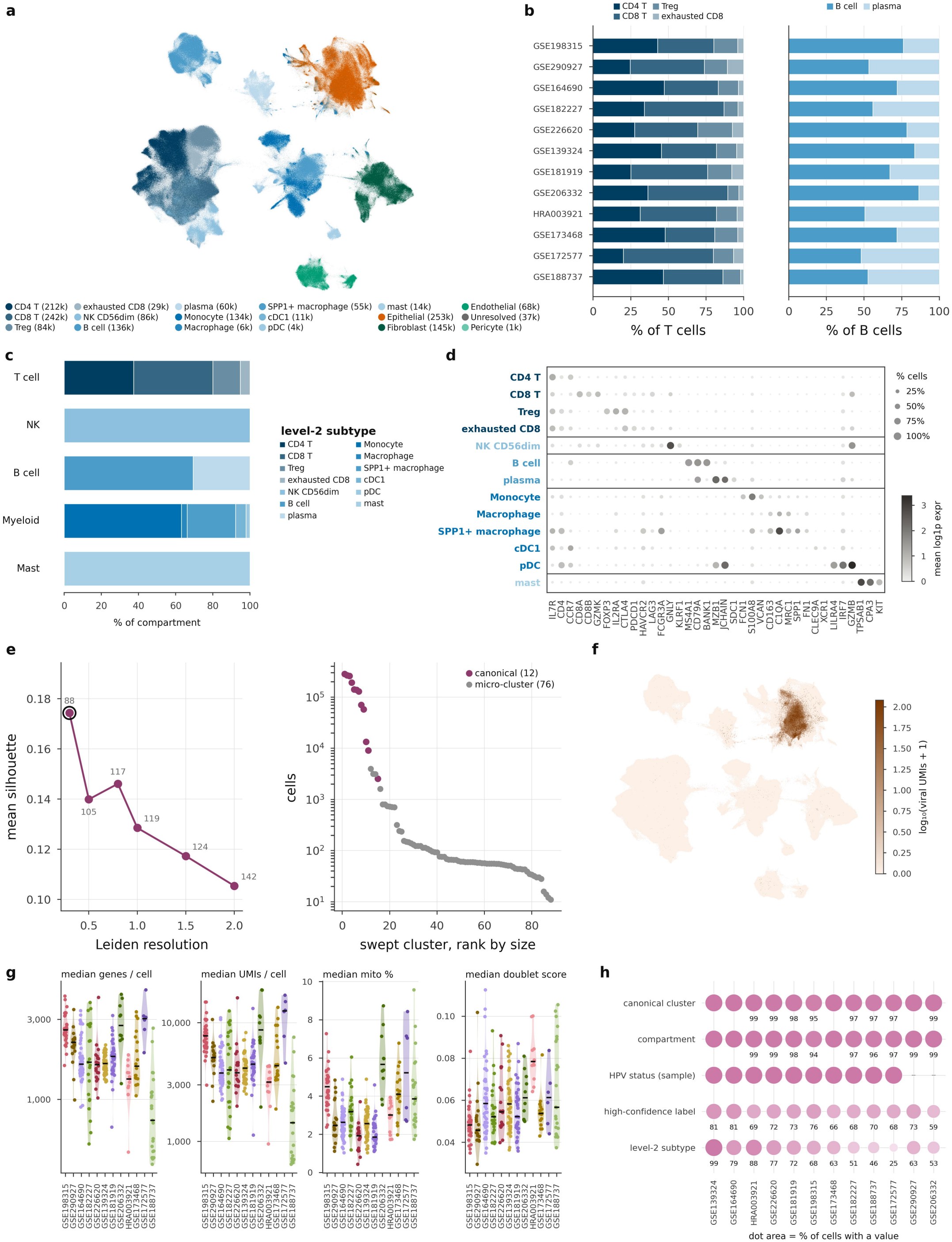
Overview of the integrated final atlas as a resource. (**a**) The 13 level-2 immune subtypes on the scVI embedding (compartment hue, stepped by lightness within a compartment; n per subtype in the key). (**b**) Study-by-study composition of the T-cell (CD4, CD8, Treg, and exhausted CD8) and B-cell (B and plasma) subtypes—the two lymphoid compartments with more than one subtype— expressed as a percentage of each compartment. (**c**) Level-2 subtypes as a percentage of each immune compartment, with the outcome of the release threshold. Subtypes are assigned to scVI sub-clusters according to the highest mean marker-gene score. The one-versus-rest AUROC of each subtype’s defining marker within its compartment quantifies how distinctly the subtype is separated. T cell (CD8, 0.81; Treg, 0.79) and B cell (B, 0.93; plasma, 0.94) pass; Myeloid (only pDC, 0.91, passes; monocyte 0.695, below the threshold; SPP1+ macrophage 0.68; cDC1 0.62; macrophage 0.55), NK and Mast (one subtype each) do not, and their stacks are hatched. (**d**) Expression of each subtype’s defining marker (as in c), alongside canonical companion markers, across subtypes. Dot area denotes percentage of cells with any count. Gradient bar shows mean log1p raw count. Rows grouped by compartment with the row labels in the compartment colour. (**e**) Left, mean silhouette of the Leiden partition of the Harmony graph ^47^ as the resolution is scanned (cluster count at each point). The selected partition for the atlas is resolution 0.3 (88 clusters, silhouette 0.174), chosen by the silhouette-maximum fallback. Right, the 88 clusters ranked by size: 12 canonical clusters (purple) hold 98.65% of cells and are the shipped canonical labels; the remaining 76 are micro-clusters of median 61 cells. (**f**) Viral UMIs per cell (atlas counts, log10(UMI + 1), capped at the 99th percentile of the 46,353 non-zero cells, 2.08) on the same embedding as a, virus-carrying cells drawn last. Measured virus is confined to epithelium. (**g**) Per-sample quality, one dot per sample, coloured by study. The median genes per cell, UMIs per cell, mitochondrial percentage and *Scrublet* doublet score ^43^ of each sample, with a violin per study and the study median as a tick. (**h**) Coverage of the released per-cell fields by study. Dot area is the percentage of a study’s cells carrying a value (printed where between 0 and 100; dash, none). Fields and studies are ordered by mean coverage. The HPV status field is a sample-level author-reported label absent for two studies.

### Batch integration

Batch integration used both *scVI* and *Harmony* with *Harmony* ^47^ chosen based on the pipeline’s batch-weighted selection score (batch mixing 0.817 vs *scVI* 0.715), while the report-only scIB benchmark ^48^ ranked *scVI* first (0.627 vs 0.373), and both embeddings were retained (Fig. 7a,b). Quantitative integration metrics confirmed well-mixed batches with preserved biology (*scVI* embedding; graph connectivity 0.94, cLISI ≈ 1.0 given the small number of coarse labels, NMI 0.70; Fig. 7c).

**Figure 7.**
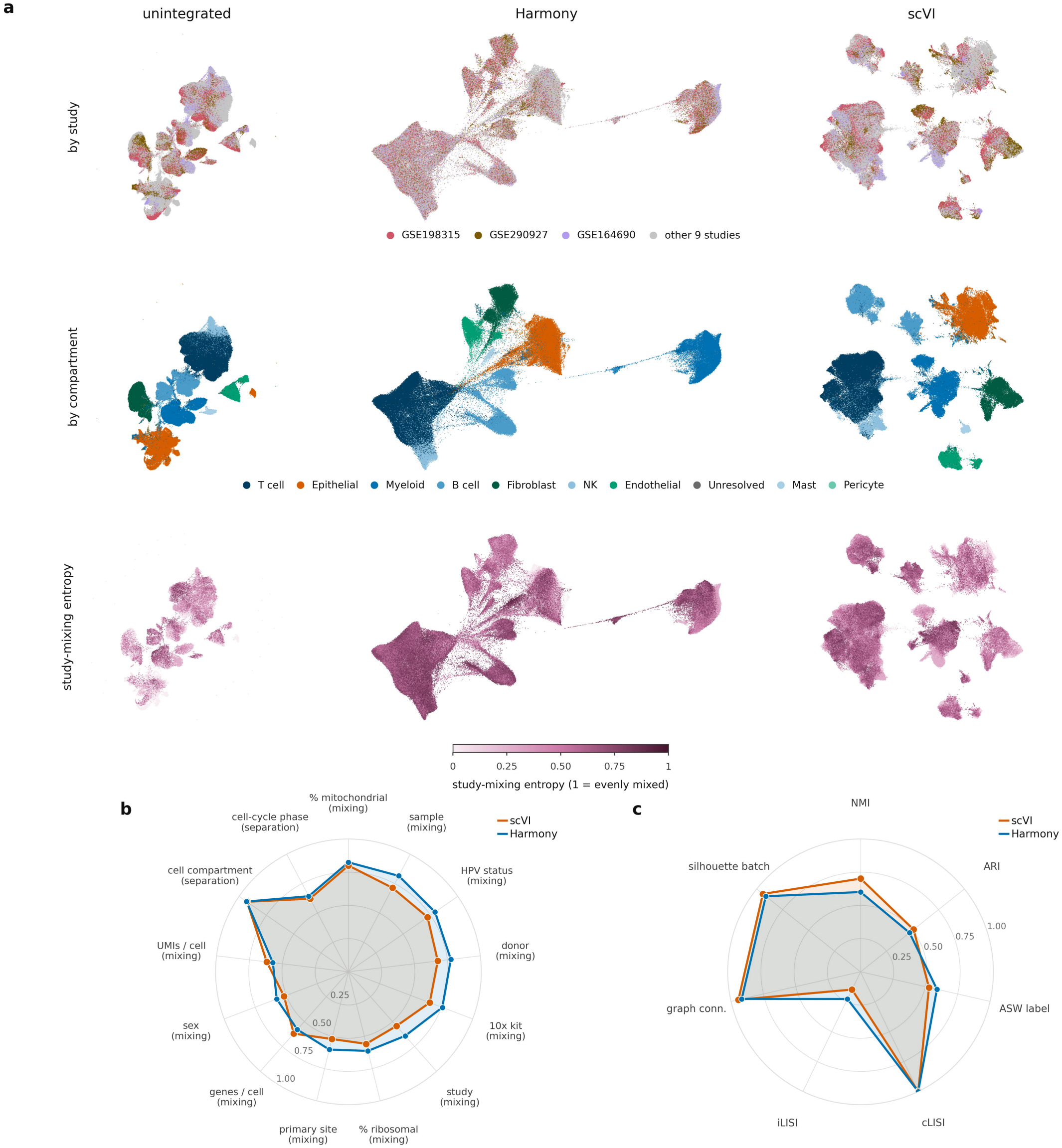
Integration comparison between Harmony and scVI. Harmony shows greater study mixing, whereas scVI shows clearer compartment separation; both preserve compartment structure. (**a**) The same cells are compared across all three embeddings, in the unintegrated PCA UMAP, the Harmony UMAP and the scVI UMAP (columns), coloured by study (top row: the three largest studies, 43.8% of the drawn cells and 44.1% of the atlas, with the other nine in grey so the effects are visible), by consensus compartment (middle row) and by per-cell study-mixing entropy (bottom row). Median entropy of the drawn cells: unintegrated 0.35, Harmony 0.66, scVI 0.55. (**b**) Thirteen covariates scored by the same neighbourhood mixing entropy under each embedding (scVI vermillion, Harmony blue). For the eleven technical and donor-level covariates, greater distance indicates better mixing; for the two biological covariates (cell compartment and cell-cycle phase), greater distance indicates better preservation (1 minus entropy). Cell-compartment mixing entropy is 0.07 under both methods, so neither erases the biological features; sample mixing is 0.71 (scVI) versus 0.82 (Harmony). (**c**) The scIB profile of the two embeddings, batch = study for the batch metrics: NMI 0.70 versus 0.60, ARI 0.51 versus 0.47, ASW label 0.53 versus 0.59, cLISI 1.00 versus 1.00, iLISI 0.15 versus 0.23, graph connectivity 0.94 versus 0.92, silhouette batch 0.94 versus 0.91 (scVI versus Harmony).

### Usage Notes

The per-sample matrices load directly into *Scanpy* ^45^ or *Seurat* ^66^, and the atlas is a standard *AnnData* object ^67^. A typical viral-stratified analysis loads *final_atlas.h5ad*, joins the per-sample author-reported metadata fields from *metadata.tsv* on the cell-level *sample_id*, joins the per-cell HPV table on the (*sample_id*, *cell_barcode*) pair, and then contrasts the microenvironment between viral-high and viral-low cells, restricting to high-confidence epithelial cells through the *consensus_label* and confidence fields. Example analysis code for this workflow is provided in the code repository (Code availability).

#### Reuse scenarios

The resource may support studies of HPV-driven HNSCC tumour biology, including: (i) *HPV-oncogene-high vs -low tumour microenvironment contrasts* within a single consistently processed cohort, stratifying cells by the per-cell HPV quantification rather than by a bulk author-reported HPV label; (ii) *HPV-positive vs HPV-negative contrasts* free of pipeline confounding across 12 studies, using *hpv_status* (author-reported; Fig. 3f) or the measured-status threshold (choose via the concordance table, **Table 8**); (iii) tumour vs adjacent-normal contrasts via the paired GSA structure; and (iv) a 1.59M-cell, multi-study benchmark for integration and annotation methods, with documented batch structure and transparent per-cell confidence tiers.

Several caveats follow from the validation above, each with corresponding usage guidance.

- **Atlas inclusion varies by HPV status.** 388 samples carry matrices and 310 are in the final atlas (Fig. 1a). The atlas samples are a curated subset that excludes TCR/V(D)J libraries and sorted or antigen-specific T-cell preparations (47 samples), tissue from patients without a head-and-neck cancer diagnosis (30) and one sample below the 50-cell floor (1). The drop is not HPV-neutral, since the most HPV-enriched contributing study (GSE180268, 38/38 author-reported HPV+), whose libraries are all TCR/V(D)J or sorted HPV-specific CD8 tumour-infiltrating lymphocyte preparations, is not in the atlas subset. For the full HPV-positive complement, users can use the per-sample matrices rather than the atlas.
- **Viral detection is conservative and chemistry-limited.** The two viral count systems (Cell Ranger single-assignment in the matrices/atlas, and the overlap-aware per-cell table) measure differently and should not be summed. We suggest that the user join the per-cell HPV table to the atlas on (*sample_id, cell_barcode*) and read viral counts from one system only. Additionally, expression positivity (≥1 UMI) will miss author-reported HPV-positive samples that lack captured viral transcripts (Fig. 1e), and droplet-based 3′ capture can lose transcripts at gene boundaries ^68^, so HPV18 transcripts may be prone to 3′-capture dropout. The viral layer records HPV transcription in profiled cells. A detected count is evidence of viral activity in that sample, but a zero does not establish absence, because single-cell capture is incomplete ^69^. For cell-level tagging, a ≥2-cell/≥2-UMI rule (two false positives considering authors report as ground truth in the benchmark) could be applied. At the sample level, the concordance table (Table 8) could be used to select a threshold.
- **Annotation reflects a two-voter consensus.** The primary consensus rests on two voters. Prefer *consensus_label* with its confidence tier, treating NK and epithelial calls as the lower-confidence compartments (per-compartment agreement 0.50 and 0.60; Fig. 3b), and the small pericyte compartment as unreliable.
- **Epithelial calls do not uniformly indicate malignancy.** CNV calling was limited to 12 samples using *Numbat*. *Numbat* validation provides per-cell *malignant_call* where available (Table **6**) and showed 35.0-fold enrichment in malignant cells over non-malignant cells (odds ratio 43.7). For the unprofiled cells, users could make tumour-versus-normal statements at the compartment level or run the pipeline’s CNV workflow.

## Code availability

The complete *ScForge* pipeline is available at https://github.com/Bose-Lab-ucalgary/scforge-release. It includes the upstream alignment and HPV-quantification workflow, the downstream atlas workflow, the GPU production workflow, the configuration (nextflow.config, config.py), and the Apptainer container definitions. The hybrid GRCh38 + 8-strain HPV reference build recipe and SHA-256 checksums are also available. Software versions are pinned in the code repository.

## Data availability

Processed data records (count matrices, metadata, HPV quantification and the integrated atlas) are deposited at Zenodo (https://doi.org/10.5281/zenodo.24949993) and are publicly available. Raw sequencing reads are available under the original study accessions as specified in Table 2. The BAM files could be generated using the *scFoge* pipeline (see code availability).

## Supporting information

Supplemental Summary 1

## Acknowledgements

The study was funded by the, Open Science Fund from University of Calgary. Computational resources were provided by the University of Calgary’s Advanced Research Computing and the Digital Research Alliance of Canada. K.M.T.H.R. is supported by Alberta Innovates.

## Author contributions

K.M.T.H.R. developed the pipeline and the hybrid human-HPV reference, processed and integrated the data, prepared the figures and developed the initial draft of the manuscript. J.A. and M.M. curated the study-level and sample-level metadata, performed technical validation. J.H. reviewed the technical validation. C.H.L. reviewed the metadata, annotation and the manuscript. K.M.T.H.R. and P.B. acquired the funding. P.B. conceived and supervised the study and reviewed the manuscript. All authors have read and approved the final manuscript.

